# Discovery of ultracompact TnpB editors enabling efficient genome editing and single-AAV in vivo delivery

**DOI:** 10.64898/2026.12.03.771067

**Authors:** Ting Zhou, Qingfeng Zhang, Zhike Lu, Hui Chen, Binglin Huang, Miao He, Lijia Ma

## Abstract

The RNA-guided DNA endonuclease TnpB is an attractive genome-editing platform for therapeutic applications owing to its ultra-compact size, which facilitates single adeno-associated virus (AAV) vector delivery. However, the most active TnpB reported to date, ISAam1, is restricted to a stringent target-adjacent motif (TAM), which limits target-site accessibility, and TnpB editing efficiency varies across orthologs and target sites. Here, we screened 45 TnpB systems associated with annotated IS605 elements from assembled bacterial and archaeal genomes, identifying eight with activity in human cells. We characterized reRNA architectures and engineered TnpB proteins to improve editing efficiency of the four most active candidates. ISPhsu TnpB, identified in this study, exhibited editing efficiency comparable to the most active previously reported ISAam1 across 14 endogenous genomic loci, achieving up to 88.63% at the best-performing site. TAM profiling further revealed broader TAM compatibility for ISPhsu and ISCath1 (NTTAA and TKAT), potentially expanding target-site accessibility. We further developed a catalytically inactive ISPhsu TnpB and achieved up to 57-fold transcriptional activation of *HBB*. Finally, we packaged the ISPhsu TnpB system into a single AAV vector and, following systemic delivery in mice, achieved dose-dependent editing efficiencies in vivo, reaching 20% at *Pcsk9* and 55% at *Rosa26* in the liver at the highest dose. Overall, those findings expand the repertoire of compact TnpB tools with efficient activity and broader TAM compatibility for genome editing and transcriptional regulation, and demonstrate their potential for single-AAV delivery.

## Introduction

The RNA-guided CRISPR/Cas system, originally discovered in prokaryotes as an adaptive immune mechanism against viruses, has been repurposed as a versatile platform for precise genome engineering[1–3]. Among these, the DNA nucleases Cas9 and Cas12 have been well-characterized and widely adapted for gene editing in a wide range of organisms. Effector domains are fused to catalytically inactive or nickase Cas9 derivatives, enabling precise DNA modifications, including insertion and deletion[4], base editing[5], and epigenetic modification[6]. The emergence of these gene editing tools provides powerful solutions for the diagnosis and treatment of various genetic diseases[7–9]. Nevertheless, the large size of the first-generation Cas9 or Cas12a proteins (typically more than 1000 amino acids (aa)) and their engineered derivatives exceeds the packaging capacity of a single adeno-associated virus (AAV) vector (∼4.7 kb), hampering efficient delivery for therapeutic applications[2, 10, 11].

Recent studies have identified a range of compact CRISPR-associated nucleases that mediate genome editing in human cells, including Nme2Cas9 (∼1,000 aa)[12], Cas12f homologs (400-700 aa)[13] and Cas12j (700-800 aa)[14]. However, increasing attention has been drawn to the even smaller nucleases, IscB (∼500 aa)[15, 16] and TnpB (∼400 aa)[17]. Among these, TnpB systems represent the minimal RNA-guided DNA nuclease, encoded by IS200/605 transposon family and considered evolutionary ancestor of Cas12. Members of IS200/605 family typically contain TnpA, a transposase that mediates transposon excision and insertion, and/or TnpB. TnpB proteins contain a single RuvC domain and are guided by RNA from the right end (RE) elements of transposons, enabling sequence specific DNA binding and cleavage. The TnpB from *Deinococcus radiodurans* (ISDra2) was the first reported TnpB Capable of RNA-guided genome editing in human cells[18]. However, its editing efficiency remained relatively modest at many endogenous loci. Subsequent studies identified even smaller TnpB ortholog, ISAam1 (369aa), which exhibited substantially higher editing efficiency, in some cases approaching those of SpCas9 at selected genomic loci[19]. However, the target-site recognition remains constrained by narrow target-adjacent motif (TAM) compatibility, with ISAam1 preferentially recognizing TTTAA TAM, while relatively modest editing efficiency at most genomic loci remain major barriers to its therapeutics translation.

In this study, we analyzed approximately 1.5 million assembled bacterial and archaeal genomes from the NCBI database and identified more than 6,000 putative TnpB systems together with their associated reRNA and TAM sequences. From these, 45 candidates were selected for validation in mammalian cells, eight of which exhibited detectable genome-editing activity. We further characterized and optimized the four most active systems. Among these, TnpB from *Phascolarctobacterium succinatutens* (ISPhsu) exhibited the highest editing efficiency, which is only 369 aa in length, representing one of the smallest RNA-guided DNA endonucleases reported to date. Across 14 endogenous genomic loci, ISPhsu achieved an average editing efficiency of approximately 43%, comparable to that of ISAam1 TnpB. Notably, TAM profiling revealed broader TAM compatibility for ISPhsu than for ISAam1. Meanwhile, ISPhsu maintained high specificity and minimal off-target activity. In addition, we demonstrated the application of TnpB for transcriptional activation. Finally, we delivered ISPhsu TnpB via a single AAV9 vector into mice and achieved efficient editing *in vivo*. Collectively, these findings expand the repertoire of compact TnpB editors and establish ISPhsu as an efficient genome-editing platform with strong potential for both basic research and therapeutic genome engineering applications.

## Results

### Functional identification and characterization of IS605 TnpB orthologs

To identify high efficiency TnpB systems with diverse TAMs, we systematically mined approximately 1.5 million assembled bacterial and archaeal genomes from the NCBI database. Subsequently, a customized genome-mining pipeline was established and adapted from previously described methods[19]. The pipeline was used to annotate TnpB and TnpA orthologs, identify transposon boundaries, and characterize the associated reRNAs and TAMs, resulting in the identification of more than 6,000 putative TnpB systems (Fig. S1). Then, we selected 45 TnpB candidates for experimental validation based on three criteria: a protein size of less than 450 amino acids, the potential to expand TAM diversity, and not previously functionally characterized in mammalian cells. These candidates were phylogenetically clustered into three distinct subclades based on TnpB effector protein alignment. Notably, the 45 selected TnpBs exhibit high evolutionary diversity and low sequence similarity (Fig. 1A), maximizing the probability of identifying nucleases with novel TAM specificities and distinct editing profiles.

**Fig. 1.**
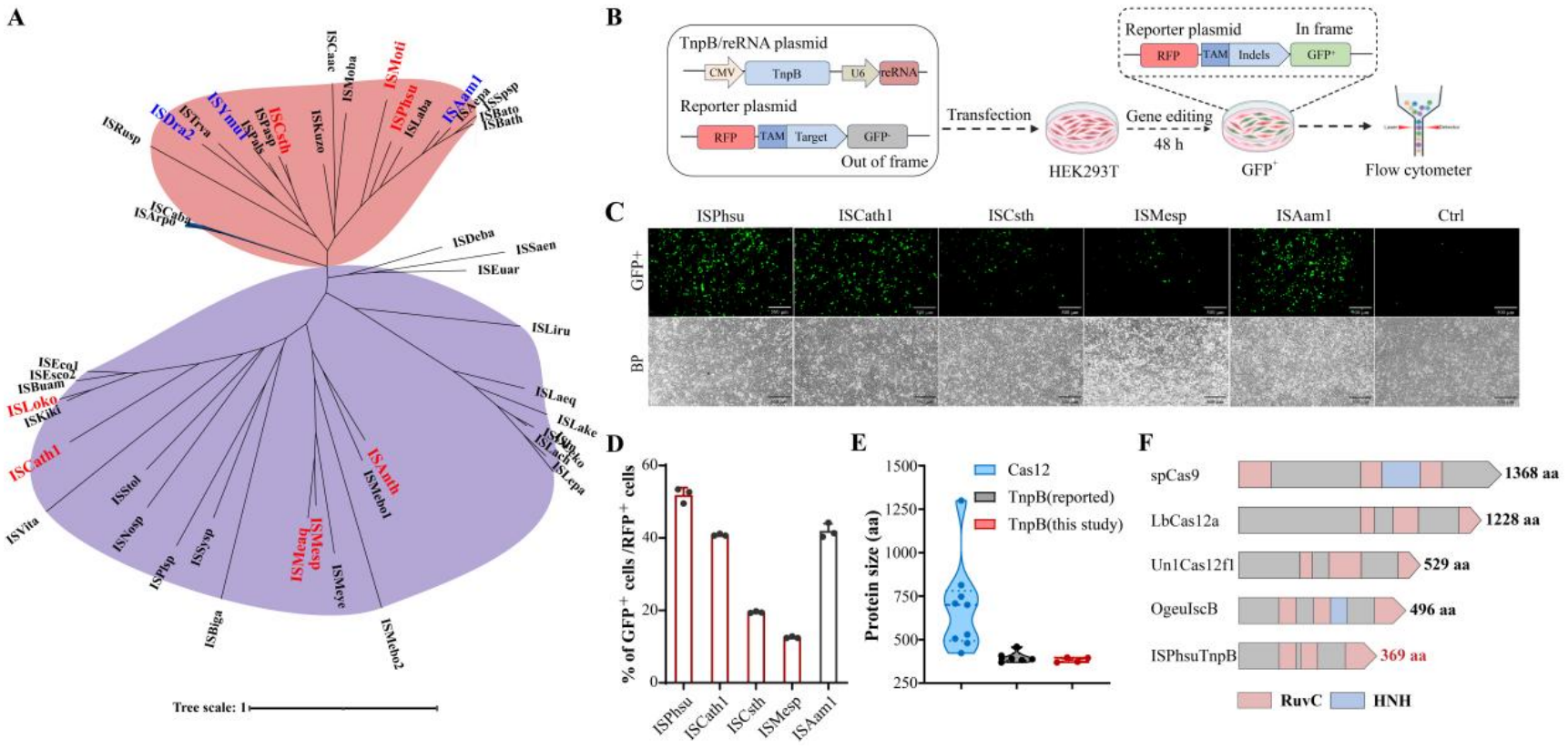
Functional identification and characterization of IS605 TnpB orthologs. **A.** Phylogenetic tree of the 45 uncharacterized TnpB orthologs. **B.** Scheme of TnpB-induced GFP activation reporter assay in HEK293T cells. **C.** Fluorescence microscopy analysis of GFP expression mediated by TnpB-reRNA co-transfection in HEK293T cells, with ISAam1 as the positive control. BF, bright field. **D.** GFP activation efficiency of the four candidate TnpB systems and the positive control (ISAam1) quantified by flow cytometry. Values and error bars represent mean and s.d. (*n* = 3). **E.** The violin plot compares the sizes of validated small Cas12 proteins, previously reported TnpB proteins, and active TnpB proteins identified in this study. **F.** Protein organization of spCas9, LbCas12a, Un1Cas12f1, OgeuIscB, and ISPhsuTnpB. Nuclease domains including RuvC and HNH, as well as protein length are indicated.

The nuclease activity of the selected TnpB systems was then evaluated using a GFP frameshift reporter assay[19]. We co-transfected HEK293T cells with a plasmid expressing TnpB and its reRNA, together with a corresponding reporter plasmid, and analyzed the GFP fluorescence 48 h after co-transfection. The reporter plasmid contains a constitutively expressed mRFP and a frameshifted GFP open reading frame (ORF), with a TnpB targeting site embedded between the mRFP and GFP sequences. The mRFP expression is used to monitor transfection efficiency. The frameshifted GFP cassette generates fluorescence only upon non-homologous end joining (NHEJ)-mediated repair of a TnpB-induced double-strand break (DSB) that restores the GFP reading frame (Fig. 1B). Among the 45 TnpB systems tested, eight candidates showed reliable editing activity, with efficiencies ranging from 2% to 53% (Fig. S2A). Notably, the TnpB from *Phascolarctobacterium succinatutens* (ISPhsu) exhibited the highest activity, achieving 53% GFP restoration and surpassing that of ISAam1, a previously reported highly active TnpB for genome editing (Fig. 1C, D)[19]. Phylogenetic analysis further showed that ISPhsu clustered within the same major clade as ISDra2, ISAam1, and ISYmu1[19], and its superior activity in our screen further distinguished it as the lead candidate for downstream characterization (Fig. 1A).

From these eight active candidates, we selected four TnpBs (ISPhsu, ISCath1, ISCsth, and ISMesp) for further characterization and optimization, prioritizing those with high editing activity, compact size, and diverse TAM preferences. The four selected TnpB are highly compact, ranging from 369 to 397 amino acids, smaller than previously reported miniature Cas12 nucleases and comparable in size to previously characterized TnpBs (Fig. 1E). Notably, ISPhsu, which exhibited the highest activity among the candidates, is only 369 aa in length (approximately one-quarter the size of SpCas9) and represents one of the smallest RNA-guided genome-editing proteins reported to date. Unlike SpCas9[20] and OgeuIscB[21], which contain both HNH and RuvC nuclease domains, ISPhsu contains only the RuvC domain. This RuvC-only architecture is consistent with the proposed evolutionary model that TnpB represents the ancestral core of Cas12(Fig. 1F)[22]. Its compact size facilitates single-AAV delivery, supporting its potential for in vivo genome editing.

### Characterization of TnpB-associated reRNA and TAM sequences

We next examined the reRNA scaffold length requirements of the four selected TnpB orthologs. Previous studies have reported a broad range of functional reRNA scaffolds length (120-300 nt) across different TnpB systems[19]. We initially selected a 200-nt scaffold for testing (Fig. 1C, 1D) to minimize the risk of overlooking active candidates due to an insufficient scaffold. We then progressively truncated the scaffold from the 5’ end in 20-nt increments, generating variants ranging from 200 to 100 nt, to identify the minimum scaffold length required to maintain efficient editing activity, as shorter reRNAs are favored for in vivo delivery[19]. Among the four TnpB orthologs, the optimal scaffold lengths were 140 to 160 nt (Fig. 2A).

**Fig. 2.**
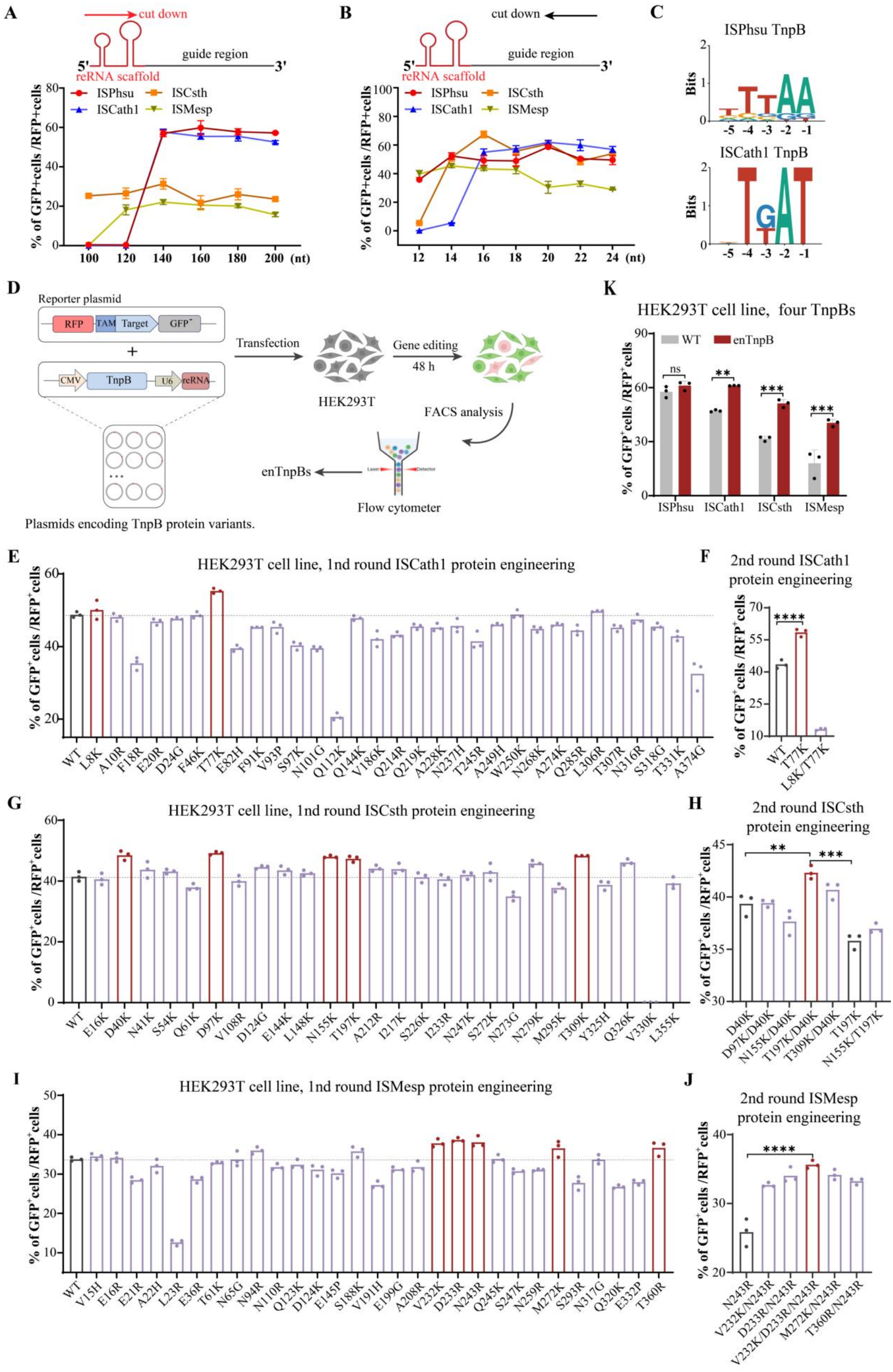
Characterization of TnpB-associated reRNA and TAM sequences, and rational engineering of TnpB variants for enhanced cleavage efficiency. **A.** Editing efficiencies of TnpB orthologs with reRNA scaffolds progressively truncated from the 5’ end. **B.** Editing efficiencies of TnpB orthologs with guide lengths ranging from 12 to 24 nt. **C.** TAM logos for ISPhsu and ISCath1 TnpB systems. Positions -1 to -5 represent the five nucleotides of the TAM, numbered relative to the target sequence (position -1 is immediately adjacent to the target). **D.** Scheme of the two-round protein engineering strategy. **E.** First-round screening of ISCath1 TnpB single mutants. Mutants selected for the second round are highlighted in red. **F.** Second-round screening of ISCath1 TnpB variants combining L8K and T77K. **G.** First-round screening of ISCsth TnpB single mutants. Mutants selected for the second round are highlighted in red. **H.** Second-round screening of ISCsth TnpB variants combining D40K with other arginine substitutions. **I.** First-round screening of ISMesp TnpB single mutants. Mutants selected for the second round are highlighted in red. **J.** Second-round screening of ISMesp TnpB variants combining N243R with other arginine substitutions. **K.** Comparison of editing efficiencies of the four TnpB proteins before and after engineering. Values and error bars represent mean and s.d. (*n* = 3).

Previous studies have shown that truncation of disordered regions in Cas12f sgRNA could improve editing efficiency[23]. Therefore, we used RNAfold to predict the secondary structures of reRNAs and generated 2-5 variants for each TnpB by truncating the disordered regions (DRs)[24–26]. This approach yielded modest improvements in editing efficiency for ISCath1 and ISMesp but did not improve the activity of ISPhsu and ISCsth (Fig. S3-S6).

Next, using the optimal scaffold identified above, we systematically assessed the effect of guide length on editing activity. We truncated the 3’ guide region of the reRNA in 2-nt increments to generate guide lengths ranging from 12-24 nt and evaluated the editing activity using the GFP frameshift reporter assay. The optimal guide lengths varied among the four TnpB orthologs, falling within a range of 14-20 nt (Fig. 2B). Notably, ISPhsu and ISMesp retained ∼40% editing activity with 12-nt guides, whereas ISCath1 and ISCsth dropped sharply at these short guide lengths. These results highlight substantial differences in guide-length requirements among TnpB orthologs. Based on these results, we selected guide lengths of 20 nt for ISPhsu and ISCath1, 16 nt for ISCsth and 14 nt for ISMesp (Fig. 2B).

The TAM preference of the identified TnpB orthologs were initially predicted using the model employed in our genome-mining pipeline (Fig. S1). To experimentally determine the TAM preference, we performed TAM profiling for the two most active TnpBs, ISPhsu and ISCath1, in HEK293T cells (Fig. S7). Specifically, a TAM-screening reporter was constructed by replacing the native TAM sequence in the GFP frameshift reporter system with a randomized 5’-NNNNN-3’ TAM library. The reporter library was transfected with TnpB-reRNA into HEK293T cells, and the editing efficiency was subsequently quantified by deep sequencing (Fig. S7).

The results showed that ISPhsu preferentially recognized an NTTAA motif, with a modest preference for thymine at the -5 position (the distal nucleotide of the 5-nt TAM). Genome-wide analysis further indicated that this NTTAA motif provides access to ∼38.4 million genomic sites (with a 20-bp guide), representing a ∼2.4-fold increase over the ∼15.8 million sites accessible via the canonical TTTAA motif. Meanwhile, ISCath1 displayed a distinct consensus TAM of TKAT (K = G or T), which also provides a substantially broader target compatibility than its initially predicted TTGAT motif (Fig. 2C). Collectively, these results demonstrate that both ISPhsu and ISCath1 TnpBs exhibit greater TAM compatibility than anticipated, thereby significantly expanding the targetable genomic space for compact TnpB-mediated genome editing.

### Rational protein engineering for enhancing cleavage efficiency of TnpBs

To further improve the editing efficiency of the four TnpB orthologs (ISPhsu, ISCath1, ISCsth, ISMesp), we performed protein engineering and screened for hyperactive variants using the GFP frameshift reporter assay with their respective optimal scaffold identified above. Previous study of CRISPR-associated nucleases engineering demonstrated that enhancing the interaction of nuclease with its cognate guide RNA, as well as its binding to target DNA, can improve cleavage efficiency[23, 27, 28]. To this end, we firstly performed multiple sequence alignment of each TnpB ortholog with ISDra2 TnpB and other annotated homologs to identify non-conserved residues. Neutral or negatively charged residues at these positions were then systematically substituted with positively charged amino acids (lysine, arginine, or histidine), or with nonpolar residues (glycine or proline) to enhance interactions with nucleic acids and stabilize local structural properties[18, 23]. Approximately 30 variants were engineered for each TnpB ortholog. These variants were individually co-transfected with the reporter plasmid into HEK293T cells, and the editing efficiency was quantified by flow cytometry (Fig. 2D).

Screening of single amino acid substitutions identified variants with enhanced editing activity for ISCath1, ISCsth and ISMesp (Fig. 2E, G and I). For ISCath1, only two substitutions outperformed the wild-type, and their combination yielded no further improvement (Fig. 2F). For ISCsth and ISMesp, we prioritized substitutions from the top five mutants that outperformed the wild-type, and combined these beneficial mutations to generate double or triple mutants for a second-round of screening. Among these resulting variants, the ISCsth D40K/T197R double mutant and the ISMesp V232K/D233R/N243R triple mutant exhibited greatest improvements in editing efficiency over their respective wild-type proteins (Fig. 2H, J). None of the ISPhsu single mutants surpassed the wild-type activity (Fig. S8). We hypothesize that the limited improvement observed for ISPhsu is due to its already high baseline activity at the tested target site (∼68%), which may constrain further gains through enhanced TnpB-reRNA or TnpB-DNA interactions.

Overall, after two rounds of protein engineering screening, the editing efficiency of ISCath1, ISCsth and ISMesp were increased by 29.8%, 61.6%, and 124%, relative to their wild-type levels, respectively (Fig. 2K).

### Validation of genome-editing activity of TnpB orthologs

To assess the generalizability of TnpB editing, we evaluated the two most active systems, ISPhsu and the engineered ISCath1 (T77K), across 14 endogenous genomic loci harboring matched TAMs, with ISAam1 included as a benchmark reference. All-in-one plasmids encoding TnpB together with GFP and the corresponding reRNA were constructed and transfected into HEK293T cells. Forty-eight hours post-transfection, GFP-positive cells were isolated by fluorescence-activated cell sorting (FACS) and indel frequencies were quantified by amplicon sequencing (Fig. 3A). Across these target loci, ISPhsu and ISCath1 (T77K) achieved editing efficiency ranging from 3.64% to 88.63% and 7.77% to 64%, respectively (Fig. 3B). ISPhsu outperformed ISAam1 at four loci (*DNMT3b*, *AGBL1-2*, *MAPK8*, and *VEGFA*), while ISCath1 (T77K) showed higher activity at three distinct loci (*DNMT1*, *DNMT3b*, and *MECP2*). The average editing efficiency of ISPhsu was comparable to that of ISAam1, whereas ISCath1 (T77K) showed a lower average activity (Fig. 3C). These results highlight the locus-dependent activity of TnpB orthologs and the potential of newly identified variants to improve editing efficiency at specific genomic targets. To further confirm its editing capability in a different cellular background, we assessed the activity of ISPhsu in HeLa cells. Across six endogenous loci, ISPhsu achieved editing efficiencies ranging from 20% to 54% (Fig. 3D), validating its robust genome-editing activity in an additional human cell line.

**Fig. 3.**
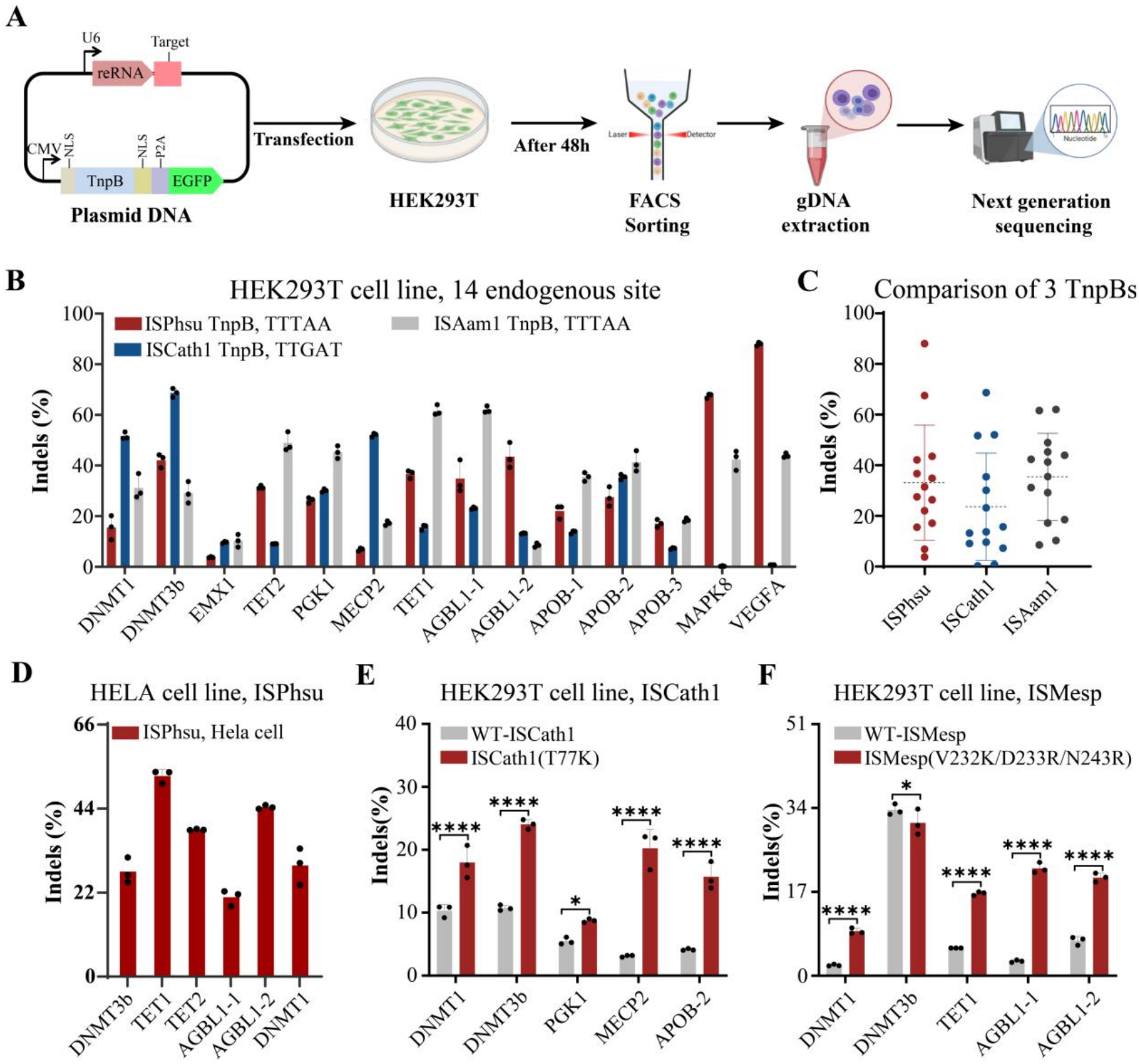
Comprehensive validation of genomic editing efficiency of TnpBs in human cell lines. **A.** Workflow for determining genome editing efficiency of TnpBs in human cell lines. **B.** The editing efficiency of the ISPhsu, ISCath1 (T77K) and ISAam1 TnpB were evaluated at 14 genomic loci in human HEK293T cells. **C.** Comparison of editing efficiencies across 14 genomic loci in HEK293T cells for ISPhsu, ISCath1, (T77K) and ISAam1 TnpB. Data points represent individual target sites (*n* = 14, from panel B); center line indicates the mean, and whiskers indicate the minimum to maximum. **D.** The editing efficiency of the ISPhsu TnpB was evaluated at 6 genomic loci in HeLa cells. **E, F.** Comparison of indel frequencies between WT TnpB and engineered variants at five endogenous sites in HEK293T cells: ISCath1 (T77K) in E and ISMesp (V232K/D233R/N243R) in F. Values and error bars represent mean and s.d. (*n* = 3).

We next compared the editing activity of engineered ISCath1 and ISMesp variants with their respective wild-type TnpBs at five endogenous loci in HEK293T cells. At nearly all tested loci, ISCath1 (T77K) and ISMesp (V232K/D233R/N243R) outperformed their corresponding wild-type proteins, exhibiting 0.6- to 6.4-fold higher editing efficiencies. These results further validate that the combined optimization of reRNA scaffold and protein engineering is an effective strategy for enhancing TnpB-mediated genome editing (Fig. 3E, F).

### Evaluation of genome-editing specificity of TnpB orthologs

Next, we assessed target specificity of the four TnpB orthologs. We first introduced single-nucleotide and adjacent double-nucleotide mismatches along the guide sequence and evaluated mismatch tolerance of ISPhsu and ISCath1 (T77K) using the GFP frameshift reporter assay. Both orthologs exhibited position-dependent mismatch tolerance, with greater sensitivity to mismatches in the TAM-proximal region than in the TAM-distal region, suggesting the presence of a seed-like region, similar to those described in Cas9 and Cas12 systems. Notably, ISPhsu showed relatively high tolerance to mismatches at the first nucleotide adjacent to the TAM, whereas mismatches at positions 2-6 more substantially reduced editing activity (Fig. 4A). This suggests a local structural tolerance to single-nucleotide distortion, buffered by its strong TAM anchoring[29, 30]. In contrast, ISCath1 (T77K) was more sensitive to mismatches in the TAM-proximal region (Fig. 4B), reflecting a more rigid checkpoint. Double-nucleotide mismatches generally resulted in more pronounced reductions in editing activity in both orthologs[31, 32]. We further evaluated the lower-activity orthologs ISCsth (D40K/T197R) and ISMesp (V232K/D233R/N243R) and observed a similar positional mismatch sensitivity pattern to that of the ISPhsu and ISCath1 (T77K) (Fig. S9). Together, these results suggest that a TAM-proximal (12-14 nt) seed region represents a conserved feature of TnpB-mediated target recognition.

**Fig. 4.**
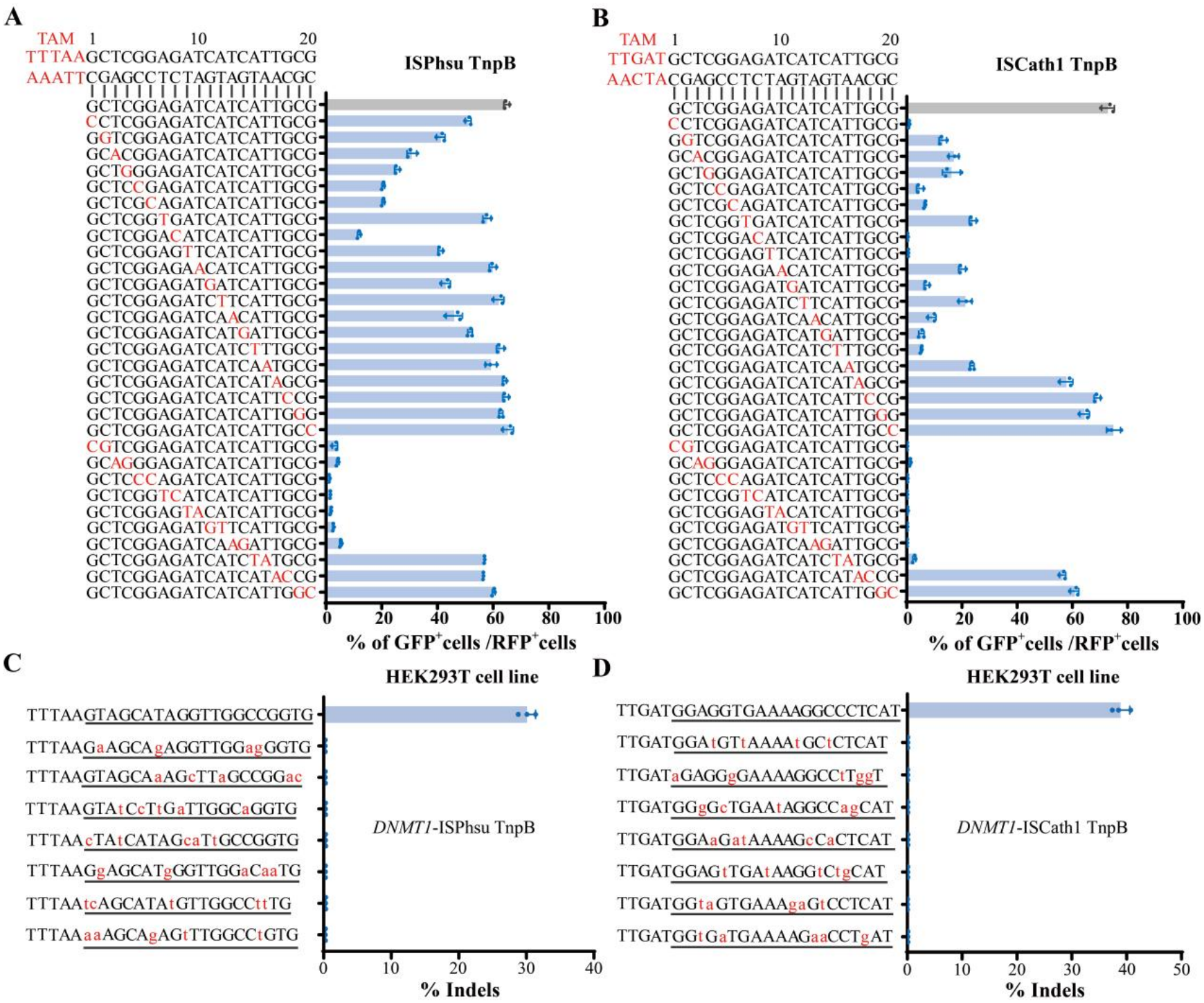
Specificities of ISPhsu and ISCath1 (T77K) **TnpB-mediated genome editing in human cells. A.** Mismatch tolerance of ISPhsu TnpB (TAM: TTTAA) to 1-nt or 2-nt mismatches in the reRNA guide. **B.** Mismatch tolerance of ISCath1 TnpB (TAM: TTGAT) to 1-nt or 2-nt mismatches in the reRNA guide. **C, D.** Off-target efficiency of ISPhsu and ISCath1 TnpB at seven predicted off-target sites of the *DNMT1* gene. The underlined sequences represent the on-target or predicted off-target sites. The mismatches were labeled in red and lowercase. Each point represents the editing efficiency of independent biological replicate by deep sequencing analysis. Values and error bars represent mean and s.d. (*n* = 3).

To further evaluate off-target activity, we identified potential off-target loci for *DNMT1*-targeting reRNAs of ISPhsu and ISCath1 (T77K) using Cas-OFFinder. Targeted sequencing revealed no measurable editing at any of the predicted sites for either ISPhsu or ISCath1 (T77K) (Fig. 4C, D), suggesting minimal detectable off-target activity at the examined loci.

### Development of a catalytically inactive TnpB for transcriptional activation

Catalytically inactive CRISPR nucleases have been widely adapted for applications including base editing and transcriptional regulation[33, 34]. Given ISPhsu’s compact size, high editing efficiency, and relatively broad TAM compatibility, we investigated its potential as a programmable DNA-binding platform for effector domain fusion. We first generated a catalytically inactive TnpB (dTnpB) variant. Previous structural studies of ISDra2 TnpB identified that three conserved residues (D191, E278 and D361) forming the RuvC catalytic center[22, 35]. Based on sequence alignment with ISDra2 TnpB, we identified the conserved residues in the predicted RuvC catalytic center of ISPhsu (D180, E264, and D352), and individually substituted each residue with alanine. Using the GFP frameshift reporter assay, we found that all three mutants completely lost detectable editing activity relative to wild-type ISPhsu (wt_ISPhsu) (Fig. 5A). These results indicate that D180, E264, and D352 are essential for ISPhsu nuclease activity, and we therefore selected the D180A mutant as the catalytically inactive dead ISPhsu (dISPhsu) TnpB for subsequent experiments.

**Fig. 5.**
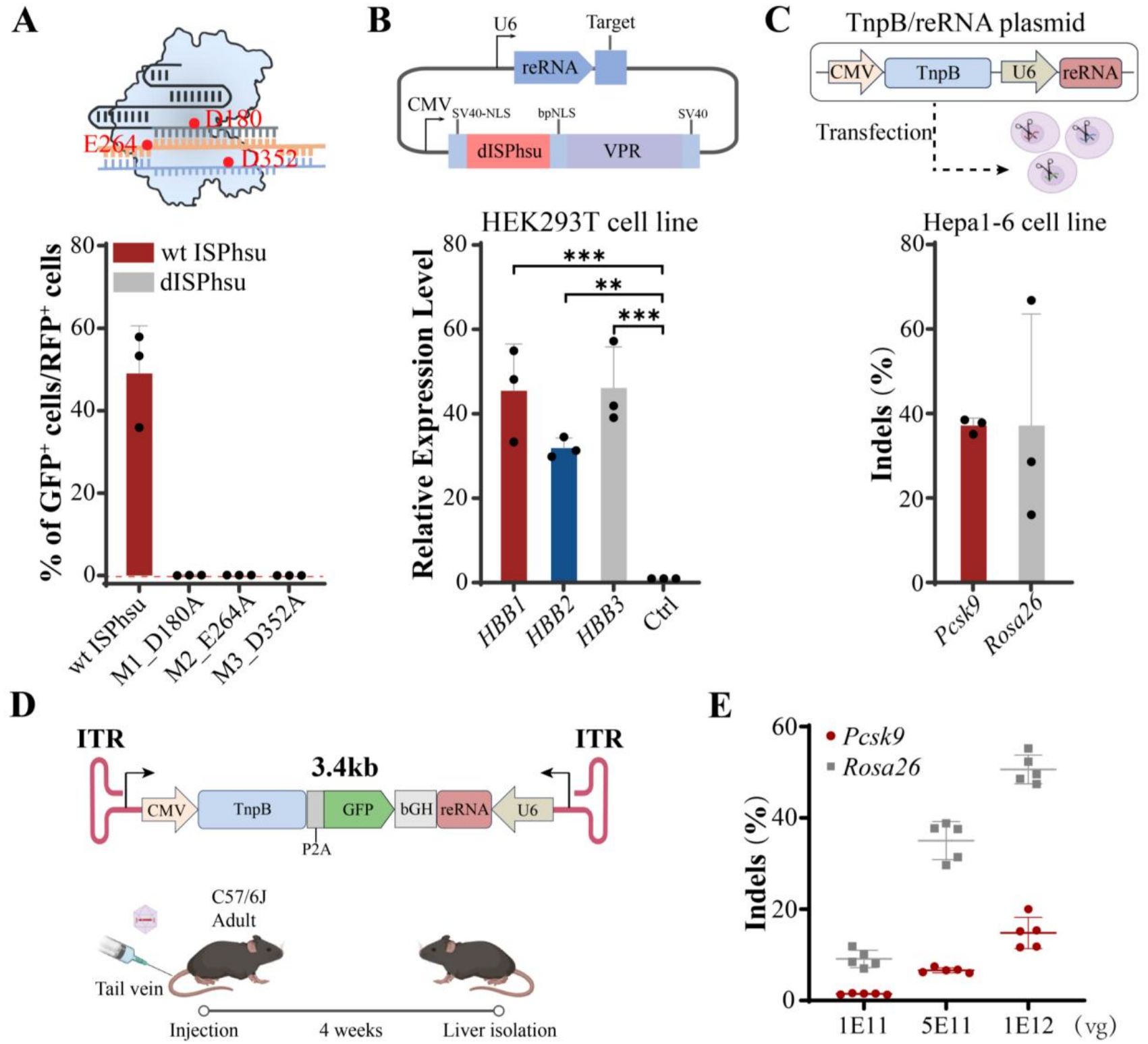
TnpB-mediated in vivo genome editing by single AAV delivery and TnpB-based gene activation. **A.** Schematic of the three conserved catalytic residues (D180A, E264A, D352A) in ISPhsu TnpB and comparison of GFP activation efficiency before and after mutation. **B.** Schematic of the dISPhsu TnpB-VPR fusion and its transcriptional activation of human *HBB* using three guide RNAs (*HBB1*∼*HBB3*) in HEK293T cells. VPR, transcriptional activation domain. **C.** The gene editing efficiency of the ISPhsu TnpB system at the *Pcsk9* and *Rosa26* sites in Hepa1-6 cell line. Values and error bars represent mean and s.d. (*n* = 3) **D.** Schematic of the single AAV9 vector (ssAAV9-TnpB-reRNA) and the intravenous tail vein injection workflow, **E.** Editing efficiency at the *Pcsk9* and *Rosa26* loci in mouse liver following different AAV9 doses (1×10^11^ vg, 5×10^11^ vg, 1×10^12^ vg per mouse). Each dot represents data from one animal; bar represents mean and s.d. of *n* = 5 animals for the different doses.

Next, we fused the transcriptional activation domain VPR[27, 36] to dTnpB (D180A) and evaluated the efficiency of dISPhsu TnpB-mediated transcriptional activation. We chose *HBB* as target gene and selected three dISPhsu targets upstream of the transcription start site (TSS). RT-qPCR analysis showed that *HBB* expression was increased by 29.8 to 57-fold across three target sites (Fig. 5B). These results demonstrate that catalytically inactive ISPhsu retains programmable DNA-binding capability and can be repurposed as a transcriptional regulatory platform. Given its compact size, dISPhsu TnpB may provide a promising alternative to existing CRISPR-based DNA-targeting systems, particularly for applications involving delivery vectors with limited cargo capacity.

### ISPhsu TnpB enables efficient in vivo editing through AAV Delivery

As an ultracompact nuclease, TnpB is well suited for single-AAV delivery, overcoming the packaging constraints associated with larger CRISPR systems. Having established ISPhsu as a highly efficient and specific genome editor in human cells and a versatile DNA-binding platform for transcriptional regulation, we next sought to assess its potential for in vivo therapeutic applications. To this end, we evaluated target sites at two murine loci. We screened multiple target sites for the *Pcsk9* locus in vitro to identify highly active candidates, while selecting the *Rosa26* target site based on a previously reported sequence[19]. These sites were then tested in Hepa1-6 cells, and the most active targets achieved approximately 40% editing efficiency at both loci (Fig. 5C, S10). The most efficient target sites were selected for subsequent in vivo editing evaluation. ISPhsu TnpB and its cognate reRNA were packaged into a single AAV9 vector and administered to adult C57BL/6J mice via tail vein injection at doses of 1×10^11^, 5×10^11^, and 1×10^12^ vector genomes (vg) per mouse (Fig. 5E, F). Four weeks after administration, genomic DNA was isolated from the liver and editing efficiency was quantified by next-generation sequencing. Efficient editing was observed at both *Rosa26* and *Pcsk9* loci, and the editing efficiencies increased in a dose-dependent manner. Notably, at the highest dose (1×10^12^ vg per mouse), editing efficiency reached 55% at the *Rosa26* locus and 20% at the *Pcsk9* locus (**Fig. 5E**). Overall, these results indicated that ISPhsu TnpB supports efficient genome editing in vivo following single-AAV delivery, highlighting its potential as a compact genome-editing platform for therapeutic applications.

## Discussion

TnpB proteins have recently emerged as a promising class of ultracompact RNA-guided nucleases with unique advantages for viral delivery and therapeutic genome editing. However, their application is limited by variable editing activity across orthologs and distinct genomic loci, as well as stringent TAM requirements that restrict target-site accessibility. In this study, we employed a systematic screening and engineering pipeline to identify and optimize compact TnpB orthologs for genome editing. Using this stepwise approach, we identified 8 active candidates from an initial set of 45 TnpBs and selected 4 for in-depth characterization and optimization. Among them, ISPhsu exhibited editing efficiencies comparable to ISAam1, while recognizing the more relaxed NTTAA TAM. Genome-wide analysis revealed ∼38.4 million genomic sites compatible with NTTAA (with a 20-bp guide), representing a ∼2.4-fold increase over the ∼15.8 million sites compatible with TTTAA. This broader TAM compatibility substantially expands the potential targeting scope of TnpB systems.

Protein engineering generated several variants with enhanced editing activity, indicating that tuning the electrostatic interactions between TnpB and reRNA or target DNA is an effective strategy to improve editing efficiency[23][37, 38]. Meanwhile, reRNA engineering identified shorter functional scaffolds, which may facilitate the development of more compact TnpB systems for AAV delivery. Although ISPhsu showed limited improvement under our current engineering strategy, its native activity is likely already near optimal. Its intrinsically high baseline activity underscores its immediate value as a highly efficient genome editor.

Beyond genome editing, we demonstrate that catalytically inactive ISPhsu retains programmable DNA-binding activity and can be repurposed for transcriptional activation. Given its substantially smaller size than Cas nuclease, dTnpB may facilitate the development of compact transcriptional regulators and other DNA-targeting tools that are more compatible with delivery vectors of limited cargo capacity.

A major advantage of TnpB systems is that their compact size is compatible with the limited packaging size of AAV vector for in vivo genome editing. We achieved efficient in vivo editing using ISPhsu TnpB following systemic AAV9 administration, supporting the feasibility of single-AAV TnpB delivery for in vivo genome editing.

Although its compact size and broad TAM compatibility make ISPhsu a highly promising candidate for in vivo applications, realizing its full therapeutic potential will require overcoming several key hurdles. Future efforts should focus on ensuring robust and consistent editing across diverse genomic contexts, alongside rigorous evaluations of off-target effects, host immunogenicity, and long-term safety. Addressing these critical factors will be essential to fully translate these compact TnpB systems from basic research tools into viable clinical therapeutics.

## Methods

### Plasmid construction

The fragments of TnpB candidates and associated reRNA scaffolds were synthesized by General Biosystems (Anhui, China) and inserted into the pAAV backbone, which was a kind gift from the Dr. Haoyi Wang’s laboratory. Codon optimization was performed for the candidate TnpB ortholog fragments by the GenSmart™ Codon Optimization. The guide sequences corresponding to different targets of reRNA were synthesized by Tsingke and cloned into the plasmid using BbsI restriction sites. The sequences are listed in Table S1-S3.

### Cell culture and transfection

Dulbecco’s modified Eagle’s medium (DMEM) supplemented with 10% fetal bovine serum (FBS, Gibco) and streptomycin (100 U mL^−1^) was used to culture HEK293T, HeLa and Hepa1-6 cell lines at 37 °C and 5% CO_2_.

All transfections were performed using Lipofectamine 3000 (Invitrogen) according to the manufacturer’s instructions (1.5 µL reagent per µg plasmid in 25 µL Opti-MEM). Before transfection, cells (2.5 × 10^5^) were seeded into 24-well plates. For the reporter assays (for example, Fig. 1B), 600 ng of TnpB-reRNA plasmids, and 400 ng of corresponding reporter plasmids were transfected into HEK293T cells. For the gene editing experiments targeting endogenous genomic loci, 1 μg of TnpB-reRNA plasmids were transfected into HEK293T, HeLa and Hepa1-6 cell lines. The transfected cells were collected 2 days after transfection for flow cytometry analysis or deep sequencing analyses.

### Fluorescent reporter assay

The construction methods of the GFP activation system were previously reported[19]. The TnpB activity, reRNA optimization and TnpB specificity were tested in human cells using the GFP activation assay. Plasmids encoding TnpB, corresponding reRNA and fluorescent reporter were transfected into HEK293T cell line using Lipofectamine 3000 (Invitrogen). The transfected cells were collected 2 days after transfection for flow cytometry analyses.

### Genome editing at endogenous sites

HEK293T, HeLa and Hepa1-6 cells were cultured in a 24-well plate and transfected with the TnpB-reRNA GFP plasmid (1 μg) using Lipofectamine 3000 (Life Technologies). At 48 h post-transfection, cells were collected, carefully resuspended, and sorted by an MA900 sorter (Sony). Genomic DNA was isolated using lysis buffer, and the target sites were PCR-amplified for deep sequencing.

### Flow cytometry

At 48 h post-transfection, HEK293T cells were dissociated with 0.25% trypsin (Gibco) and resuspended in 10% FBS DMEM. For the fluorescent reporter assay, single-cell suspensions were analyzed using a CytoFLEX LX (Beckman). For the genome editing assays at endogenous sites, the GFP-positive cells were sorted using an MA900 sorter (Sony), and their genomic DNA was subsequently extracted for further analysis, such as deep sequencing.

### TAM identification

The above GFP reporter plasmid was modified by replacing the five nucleotides at the TAM position with NNNNN. 1 μg of modified plasmid was co-transfected with 1 μg of TnpB-reRNA plasmid into HEK293T cells. At 48 hours post-transfection, genomic DNA was extracted from the cells. Following two rounds of PCR amplification, a next-generation sequencing (NGS) library was prepared from the genomic DNA. Approximately 200-bp amplicons surrounding the target loci were amplified with Q5 High-Fidelity DNA Polymerase (NEB) and a two-round polymerase chain reaction (PCR) strategy to add Illumina adaptors and unique barcodes for each sample. The libraries were subjected to Illumina NovaSeq sequencing.

### Targeted sequencing for quantifying editing efficiency

Genomic DNA (gDNA) was isolated at 48 h after transfection using a lysis buffer (10 mM Tris-HCl, pH 7.0, 0.05% SDS, 25 μg ml^-1^ proteinase K (Thermo Fisher Scientific)). Target sites were amplified using Q5 High-Fidelity DNA Polymerase (NEB). The PCR products were sequenced with Illumina platforms. Sequencing results were analyzed using Cas-analyzer (http://www.rgenome.net/cas-analyzer/). The primers used for generating amplicons, together with amplicon sequences, are shown in Supplementary Table S2.

### AAV Production and Purification

Following the preparation of the pHelper, AAV9 plasmid, and expression plasmid (pAAV-ISPhsu/ISCath1TnpB-reRNA), HEK293T cells were used for AAV packaging. HEK293T cells were plated in 175 cm^2^ flasks 12 h before transfection. And then HEK293T cells were grown to 80-90% confluence in DMEM supplemented with 10% FBS. For each flask, 30 µg of helper plasmid, 15 µg of AAV9 plasmid, and 15 µg of expression plasmid were transfected using polyethyleneimine (PEI). AAV vectors were harvested 72 h post-transfection and purified by ultracentrifugation (Optima XE-90, Beckman). The titer of the AAV was determined by RT-qPCR using the AAVp2X ChamQ Universal SYBR qPCR Master Mix (Vazyme).

### Animal Injection and Processing

All animal procedures were conducted in accordance with the guidelines and approval of the Ethics Committee of the School of Life Sciences, Westlake University. Humane care was provided to all animals throughout the study. The AAV vector was delivered via tail vein injection at doses of 1×10^11^ vg, 5×10^11^ vg, 1×10^12^ vg per mouse. The total injection volume was adjusted to 100 µL with sterile PBS (pH 7.4) for all groups. Mice were sacrificed 4 weeks post-injection, and liver tissues were harvested for genomic DNA extraction.

### Statistical analysis

All data are presented as mean ± standard deviation (s.d.) from at least three independent biological replicates (*n* ≥ 3). Statistical significance was determined using two-way analysis of variance (ANOVA) with multiple comparisons test (for multiple groups) using GraphPad Prism 9.0 (GraphPad Software). Differences were considered statistically significant at *P* < 0.05.

## Acknowledgements

We thank the Biomedical Research Core Facilities, Laboratory Animal Resource Center, and High-Performance Computer Center of Westlake University for their excellent technical assistance. Cartoons in Figures 1B, 2D, 3A, 5D, and S7 (Supporting Information) were created with BioRender.com. This research was supported by the Pioneer and Leading Goose R&D Program of Zhejiang (2024SDXHDX0003) and the National Science Foundation of China (32471533).

## Conflict of Interest

Z.L. and L.M. are co-founders of Westlake Genetech. Q.Z., H.C., and M.H. are currently full-time employees of Westlake Genetech. Ltd. The authors have filed a patent application related to this work.

## Author Contributions

T.Z., Q.Z., and Z.L. contributed equally to this work. L.M. and Z.L. conceived and supervised the project. T.Z. designed and performed the experiments, with assistance from B.H. and M.H. Z.L. and Q.Z. conducted the bioinformatics and data analysis with the help from H.C. T.Z. wrote the manuscript with the help of M.H. and L.M. All authors read and approved the manuscript.

## Notes

### Competing Interest Statement

The authors have declared no competing interest.

## References

[1] A. V. Anzalone, L. W. Koblan, and D. R. Liu, “Genome editing with CRISPR–Cas nucleases, base editors, transposases and prime editors,” Nature Biotechnology, vol. 38, no. 7, pp. 824–844, 2020/07/01 2020, doi: 10.1038/s41587-020-0561-9.

[2] J. A. Doudna, “The promise and challenge of therapeutic genome editing,” Nature, vol. 578, no. 7794, pp. 229–236, 2020/02/01 2020, doi: 10.1038/s41586-020-1978-5.

[3] K. Chen, Y. Wang, R. Zhang, H. Zhang, and C. Gao, “CRISPR/Cas Genome Editing and Precision Plant Breeding in Agriculture,” Annual Review of Plant Biology, vol. 70, no. Volume 70, 2019, pp. 667–697, 2019, doi: 10.1146/annurev-arplant-050718-100049.

[4] A. C. Komor, Y. B. Kim, M. S. Packer, J. A. Zuris, and D. R. Liu, “Programmable editing of a target base in genomic DNA without double-stranded DNA cleavage,” Nature, vol. 533, no. 7603, pp. 420–424, 2016/05/01 2016, doi: 10.1038/nature17946.

[5] N. M. Gaudelli et al., “Programmable base editing of A•T to G•C in genomic DNA without DNA cleavage,” Nature, vol. 551, no. 7681, pp. 464–471, 2017/11/01 2017, doi: 10.1038/nature24644.

[6] M. Nakamura, Y. Gao, A. A. Dominguez, and L. S. Qi, “CRISPR technologies for precise epigenome editing,” Nature Cell Biology, vol. 23, no. 1, pp. 11–22, 2021/01/01 2021, doi: 10.1038/s41556-020-00620-7.

[7] T. Hampton, “With First CRISPR Trials, Gene Editing Moves Toward the Clinic,” JAMA, vol. 323, no. 16, pp. 1537–1539, 2020, doi: 10.1001/jama.2020.3438.

[8] J. D. Gillmore et al., “CRISPR-Cas9 In Vivo Gene Editing for Transthyretin Amyloidosis,” (in eng), N Engl J Med, vol. 385, no. 6, pp. 493–502, Aug 5 2021, doi: 10.1056/NEJMoa2107454.

[9] H. Frangoul et al., “CRISPR-Cas9 Gene Editing for Sickle Cell Disease and β-Thalassemia,” New England Journal of Medicine, vol. 384, no. 3, pp. 252–260, 2021/01/21 2021, doi: 10.1056/NEJMoa2031054.

[10] A. Sun et al., “The compact Casπ (Cas12l) ‘bracelet’ provides a unique structural platform for DNA manipulation,” Cell Research, vol. 33, no. 3, pp. 229–244, 2023/03/01 2023, doi: 10.1038/s41422-022-00771-2.

[11] F. Rousset and R. Sorek, “A treasure trove of molecular scissors,” (in eng), Science, vol. 374, no. 6563, pp. 37–38, Oct 2021, doi: 10.1126/science.abm2239.

[12] T. P. Huang et al., “High-throughput continuous evolution of compact Cas9 variants targeting single-nucleotide-pyrimidine PAMs,” Nature Biotechnology, vol. 41, no. 1, pp. 96–107, 2023/01/01 2023, doi: 10.1038/s41587-022-01410-2.

[13] Z. Wu et al., “Programmed genome editing by a miniature CRISPR-Cas12f nuclease,” Nature Chemical Biology, vol. 17, no. 11, pp. 1132–1138, 2021/11/01 2021, doi: 10.1038/s41589-021-00868-6.

[14] P. Pausch et al., “DNA interference states of the hypercompact CRISPR–CasΦ effector,” Nature Structural & Molecular Biology, vol. 28, no. 8, pp. 652–661, 2021/08/01 2021, doi: 10.1038/s41594-021-00632-3.

[15] H. Altae-Tran et al., “The widespread IS200/IS605 transposon family encodes diverse programmable RNA-guided endonucleases,” (in eng), Science, vol. 374, no. 6563, pp. 57–65, Oct 2021, doi: 10.1126/science.abj6856.

[16] K. Kato et al., “Structure of the IscB-ωRNA ribonucleoprotein complex, the likely ancestor of CRISPR-Cas9,” (in eng), Nat Commun, vol. 13, no. 1, p. 6719, Nov 7 2022, doi: 10.1038/s41467-022-34378-3.

[17] T. Karvelis et al., “Transposon-associated TnpB is a programmable RNA-guided DNA endonuclease,” (in eng), Nature, vol. 599, no. 7886, pp. 692–696, Nov 2021, doi: 10.1038/s41586-021-04058-1.

[18] G. Sasnauskas et al., “TnpB structure reveals minimal functional core of Cas12 nuclease family,” (in eng), Nature, vol. 616, no. 7956, pp. 384–389, Apr 2023, doi: 10.1038/s41586-023-05826-x.

[19] G. Xiang et al., “Evolutionary mining and functional characterization of TnpB nucleases identify efficient miniature genome editors,” (in eng), Nat Biotechnol, vol. 42, no. 5, pp. 745–757, May 2024, doi: 10.1038/s41587-023-01857-x.

[20] H. Nishimasu et al., “Crystal Structure of Cas9 in Complex with Guide RNA and Target DNA,” Cell, vol. 156, no. 5, pp. 935–949, 2014/02/27/ 2014, doi: 10.1016/j.cell.2014.02.001.

[21] G. Schuler, C. Hu, and A. Ke, “Structural basis for RNA-guided DNA cleavage by IscB-ωRNA and mechanistic comparison with Cas9,” Science, vol. 376, no. 6600, pp. 1476–1481, 2022, doi: doi:10.1126/science.abq7220.

[22] R. Nakagawa et al., “Cryo-EM structure of the transposon-associated TnpB enzyme,” Nature, vol. 616, no. 7956, pp. 390–397, 2023/04/01 2023, doi: 10.1038/s41586-023-05933-9.

[23] T. Wu et al., “An engineered hypercompact CRISPR-Cas12f system with boosted gene-editing activity,” Nature Chemical Biology, vol. 19, no. 11, pp. 1384–1393, 2023, doi: 10.1038/s41589-023-01380-9.

[24] X. Zhang et al., “Engineered circular guide RNAs boost CRISPR/Cas12a- and CRISPR/Cas13d-based DNA and RNA editing,” (in eng), Genome Biol, vol. 24, no. 1, p. 145, Jun 23 2023, doi: 10.1186/s13059-023-02992-z.

[25] K. F. Marquart et al., “Effective genome editing with an enhanced ISDra2 TnpB system and deep learning-predicted ωRNAs,” Nature Methods, vol. 21, no. 11, pp. 2084–2093, 2024/11/01 2024, doi: 10.1038/s41592-024-02418-z.

[26] A. R. Gruber, R. Lorenz, S. H. Bernhart, R. Neuböck, and I. L. Hofacker, “The Vienna RNA websuite,” (in eng), Nucleic Acids Res, vol. 36, no. Web Server issue, pp. W70–4, Jul 1 2008, doi: 10.1093/nar/gkn188.

[27] B. P. Kleinstiver et al., “Engineered CRISPR–Cas12a variants with increased activities and improved targeting ranges for gene, epigenetic and base editing,” Nature Biotechnology, vol. 37, no. 3, pp. 276–282, 2019/03/01 2019, doi: 10.1038/s41587-018-0011-0.

[28] A. Marcovitz and Y. Levy, “Frustration in protein–DNA binding influences conformational switching and target search kinetics,” Proceedings of the National Academy of Sciences, vol. 108, no. 44, pp. 17957–17962, 2011, doi: doi:10.1073/pnas.1109594108.

[29] I. Strohkendl et al., “Cas12a domain flexibility guides R-loop formation and forces RuvC resetting,” Molecular Cell, vol. 84, no. 14, pp. 2717–2731.e6, 2024, doi: 10.1016/j.molcel.2024.06.007.

[30] I. Strohkendl, F. A. Saifuddin, J. R. Rybarski, I. J. Finkelstein, and R. Russell, “Kinetic Basis for DNA Target Specificity of CRISPR-Cas12a,” Molecular Cell, vol. 71, no. 5, pp. 816–824.e3, 2018/09/06/ 2018, doi: 10.1016/j.molcel.2018.06.043.

[31] X. Kong et al., “Engineered CRISPR-OsCas12f1 and RhCas12f1 with robust activities and expanded target range for genome editing,” Nature Communications, vol. 14, no. 1, p. 2046, 2023/04/11 2023, doi: 10.1038/s41467-023-37829-7.

[32] P. D. Hsu et al., “DNA targeting specificity of RNA-guided Cas9 nucleases,” Nature Biotechnology, vol. 31, no. 9, pp. 827–832, 2013/09/01 2013, doi: 10.1038/nbt.2647.

[33] Y. B. Kim, A. C. Komor, J. M. Levy, M. S. Packer, K. T. Zhao, and D. R. Liu, “Increasing the genome-targeting scope and precision of base editing with engineered Cas9-cytidine deaminase fusions,” Nature Biotechnology, vol. 35, no. 4, pp. 371–376, 2017/04/01 2017, doi: 10.1038/nbt.3803.

[34] P. I. Thakore et al., “Highly specific epigenome editing by CRISPR-Cas9 repressors for silencing of distal regulatory elements,” Nature Methods, vol. 12, no. 12, pp. 1143–1149, 2015/12/01 2015, doi: 10.1038/nmeth.3630.

[35] D. Y. Kim et al., “Efficient CRISPR editing with a hypercompact Cas12f1 and engineered guide RNAs delivered by adeno-associated virus,” Nature Biotechnology, vol. 40, no. 1, pp. 94–102, 2022/01/01 2022, doi: 10.1038/s41587-021-01009-z.

[36] Y. Ke et al., “Engineered CRISPRa System for Precise and Multiplex Gene Regulation Using a Hybrid dCas12a Variant and Hairpin-Spacer crRNAs,” Analytical Chemistry, vol. 96, no. 6, pp. 2637–2642, 2024, doi: 10.1021/acs.analchem.3c05318.

[37] I. M. Slaymaker, L. Gao, B. Zetsche, D. A. Scott, W. X. Yan, and F. Zhang, “Rationally engineered Cas9 nucleases with improved specificity,” (in eng), Science, vol. 351, no. 6268, pp. 84–8, Jan 1 2016, doi: 10.1126/science.aad5227.

[38] J. S. Chen et al., “Enhanced proofreading governs CRISPR-Cas9 targeting accuracy,” (in eng), Nature, vol. 550, no. 7676, pp. 407–410, Oct 19 2017, doi: 10.1038/nature24268.

