## supplemental information for "Discovery of ultracompact TnpB editors enabling efficient genome editing and single-AAV in vivo delivery"

**Engineering miniature enhanced TnpB systems with robust activities for highly efficient gene editing**

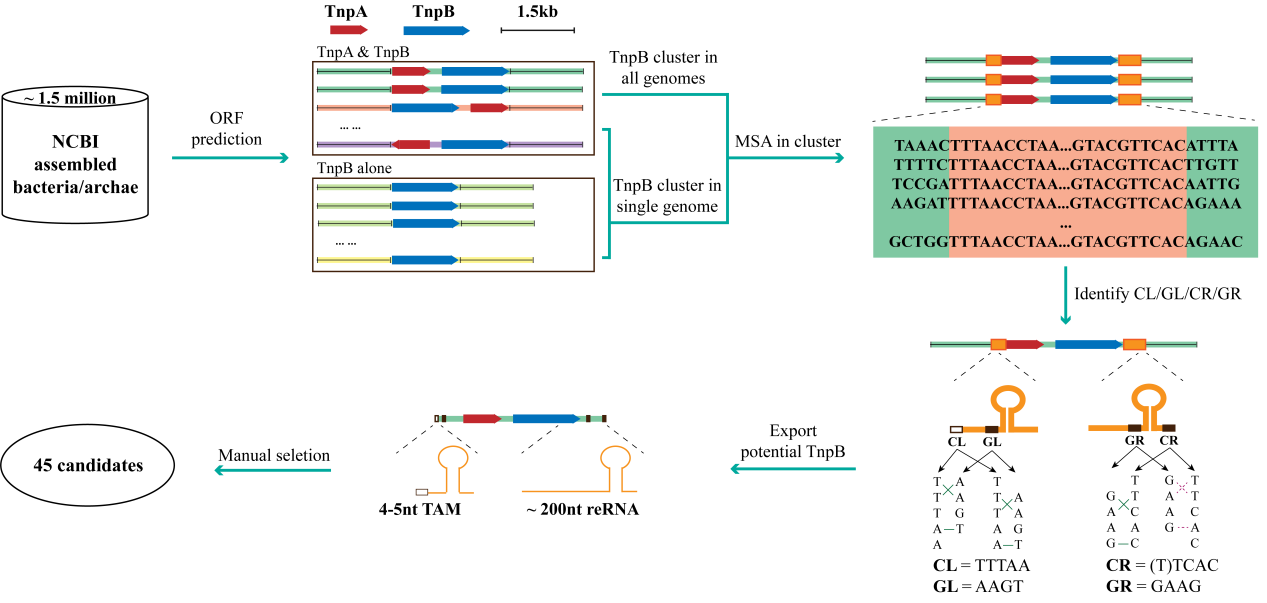

**Figure S1. Strategy for predicting the TnpB proteins, reRNA and the TAM sequence through computational screening pipeline.** The screening pipeline includes (1) ORF prediction of TnpA and TnpB from ~1.5 million assembled bacterial/archaeal genomes; (2) identification of TnpB-associated features (4‑5 nt TAM and ~200‑nt reRNA); (3) clustering of TnpB sequences across and within genomes; (4) multiple sequence alignment within clusters to extract conserved TnpB candidates; and (5) annotation of conserved cleavage sites (CL/CR) and guide regions (GL/GR), as shown in the aligned TAM‑flanking sequences below.

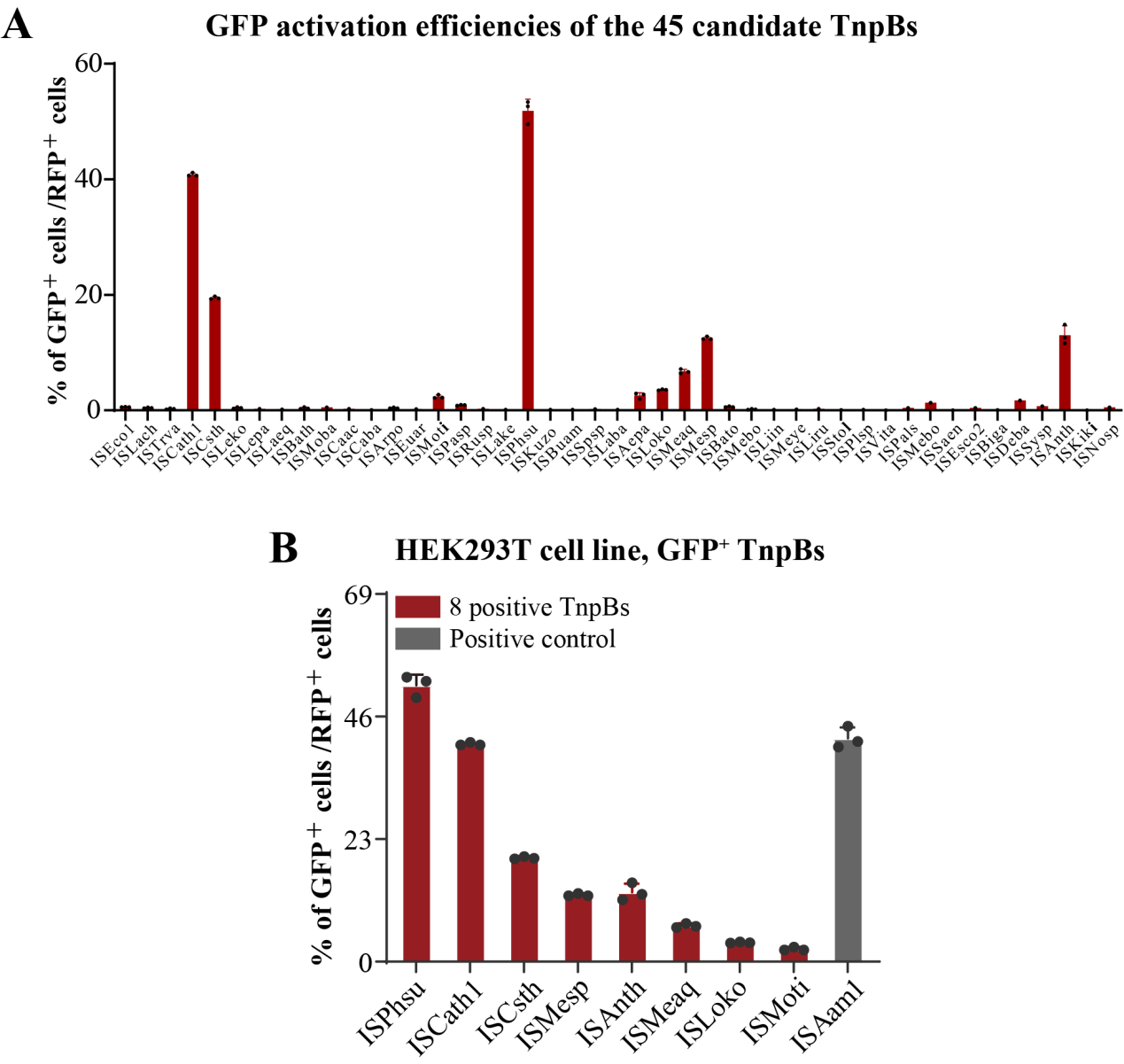

**Figure S2. Flow cytometric analysis of GFP activation efficiency in candidate TnpB systems. A.** Validation of gene editing activity for the 45 candidate TnpB proteins. **B.** GFP fluorescence activation efficiency of the eight active TnpB systems. Red bars represent GFP activation efficiency of active TnpB, and gray bars represent that of the positive control ISAam1 TnpB. Values and error bars represent mean and s.d. (*n* = 3).

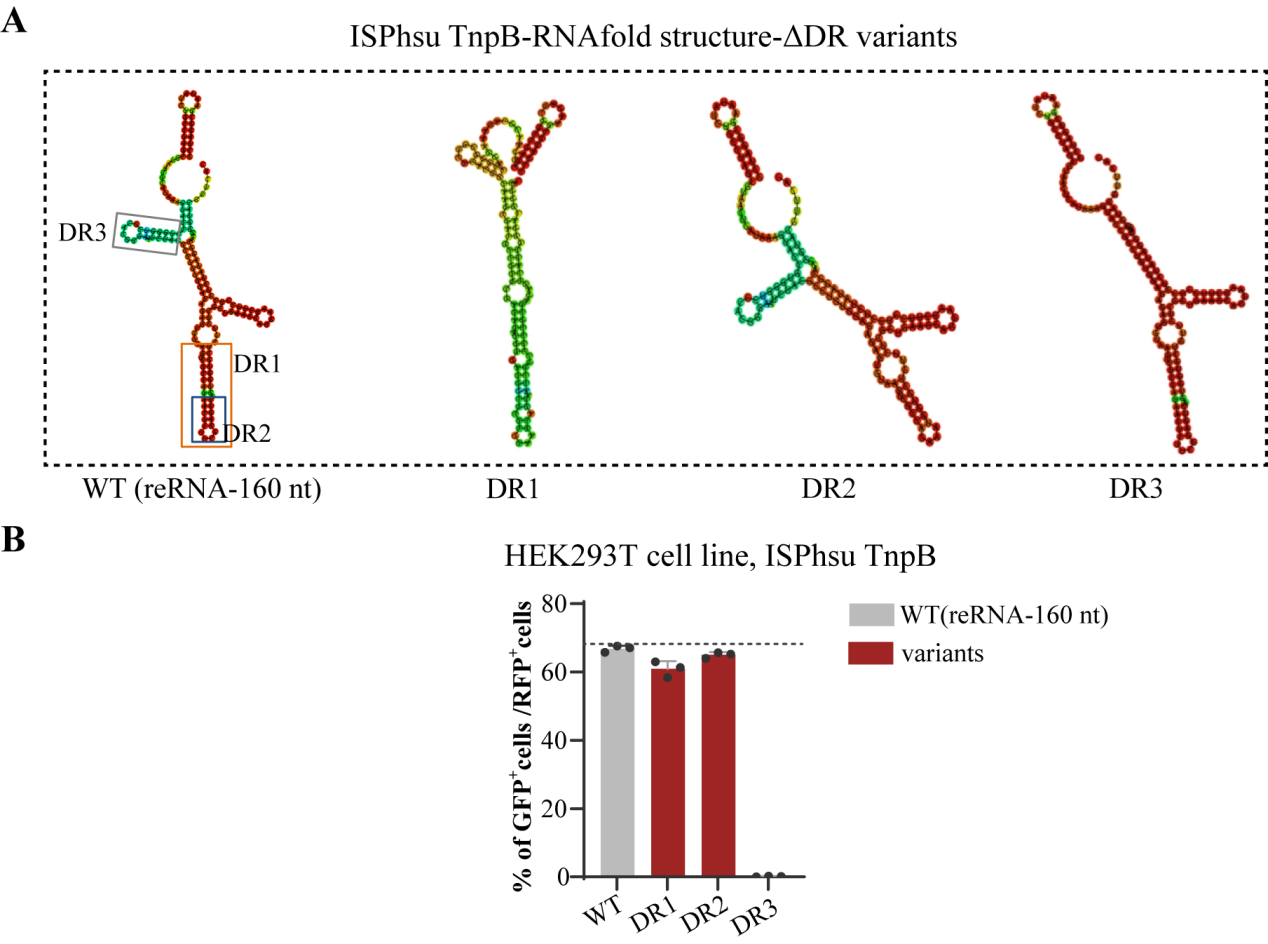

**Figure S3. Optimization of the reRNA DR truncation in the ISPhsu TnpB system. A.** Secondary structures of wild-type (WT) and five DR (disordered region) truncation mutants predicted using RNAfold, with darker red indicating greater structural stability. **B.** GFP fluorescence activation efficiency of the five DR mutants. The gray bar represents the wild-type (WT), and the optimal variant identified above is WT(reRNA-160 nt). Values and error bars represent mean and s.d. (*n* = 3).

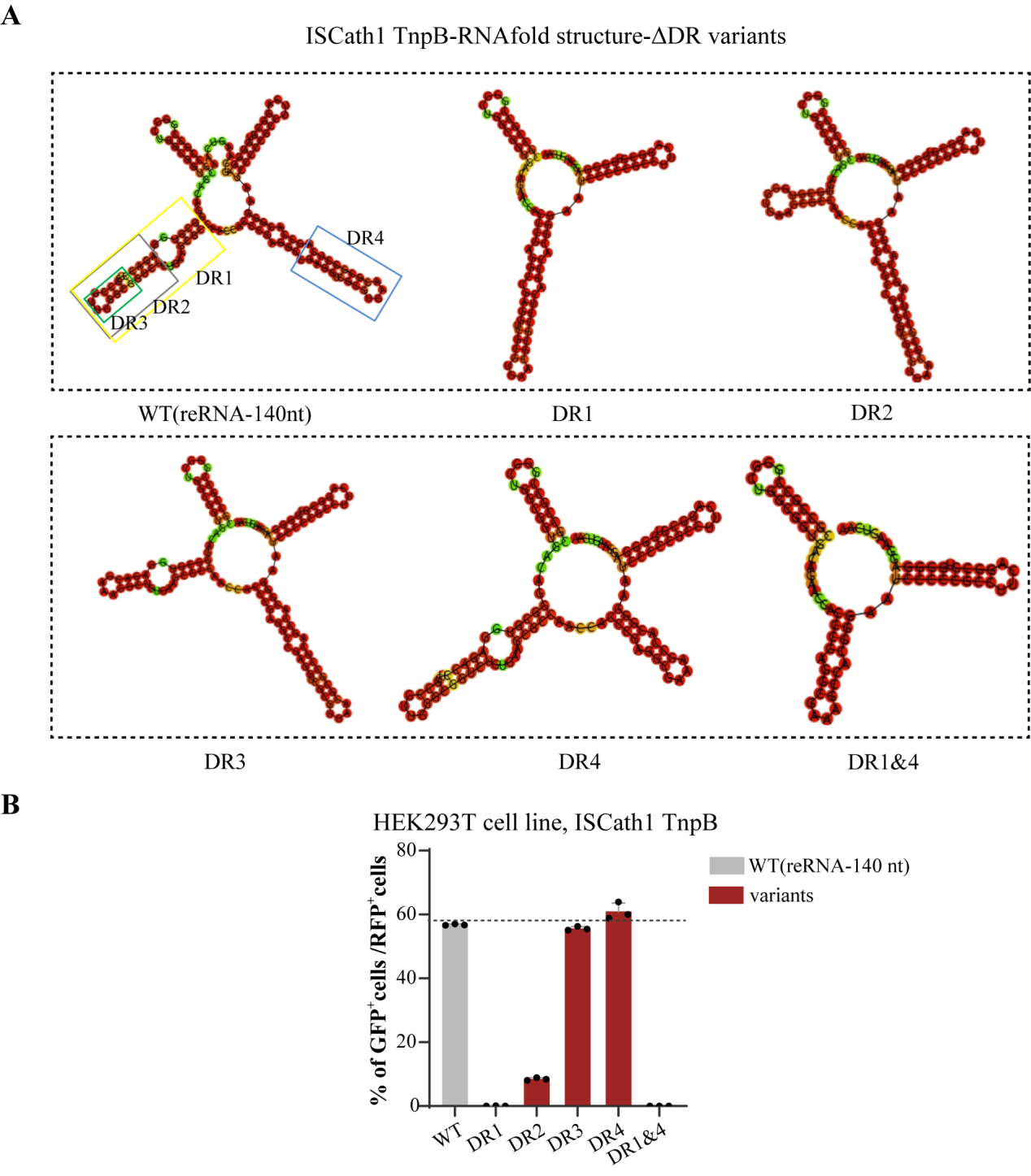

**Figure S4. Optimization of the reRNA DR truncation in the ISCath1 TnpB system. A.** Secondary structures of wild-type (WT) and five DR truncation mutants predicted using RNAfold, with darker red indicating greater structural stability. **B.** GFP fluorescence activation efficiency of the five DR mutants. The gray bar represents the wild-type (WT), and the optimal variant identified above is DR4 variant. Values and error bars represent mean and s.d. (*n* = 3).

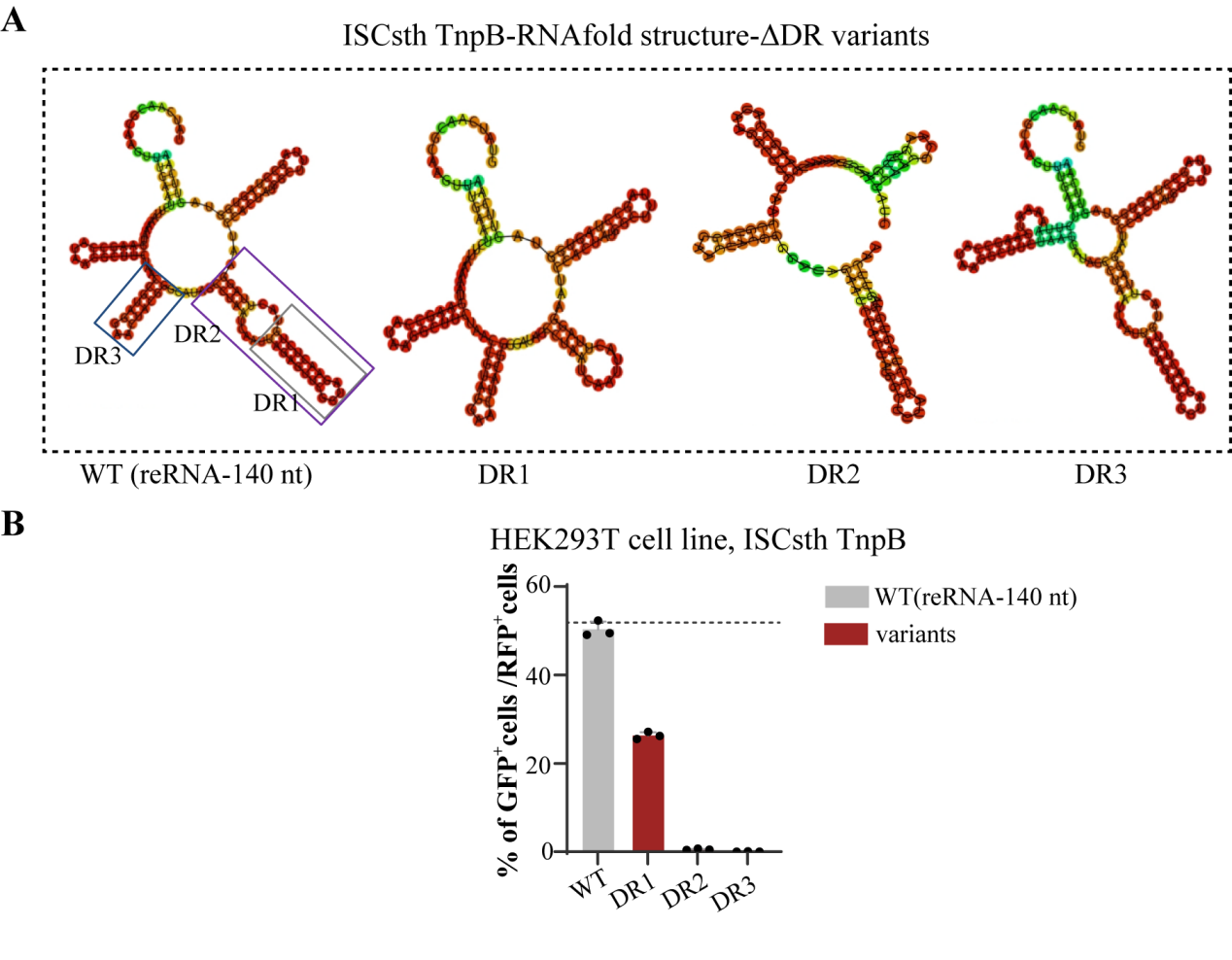

**Figure S5. Optimization of the reRNA DR truncation in the ISCsth TnpB system. A.** Secondary structures of wild-type (WT) and three DR truncation mutants predicted using RNAfold, with darker red indicating greater structural stability. **B**. GFP fluorescence activation efficiency of the three DR mutants. The gray bar represents the wild-type (WT), and the optimal variant identified above is WT (reRNA-140 nt) variant. Values and error bars represent mean and s.d. (*n* = 3).

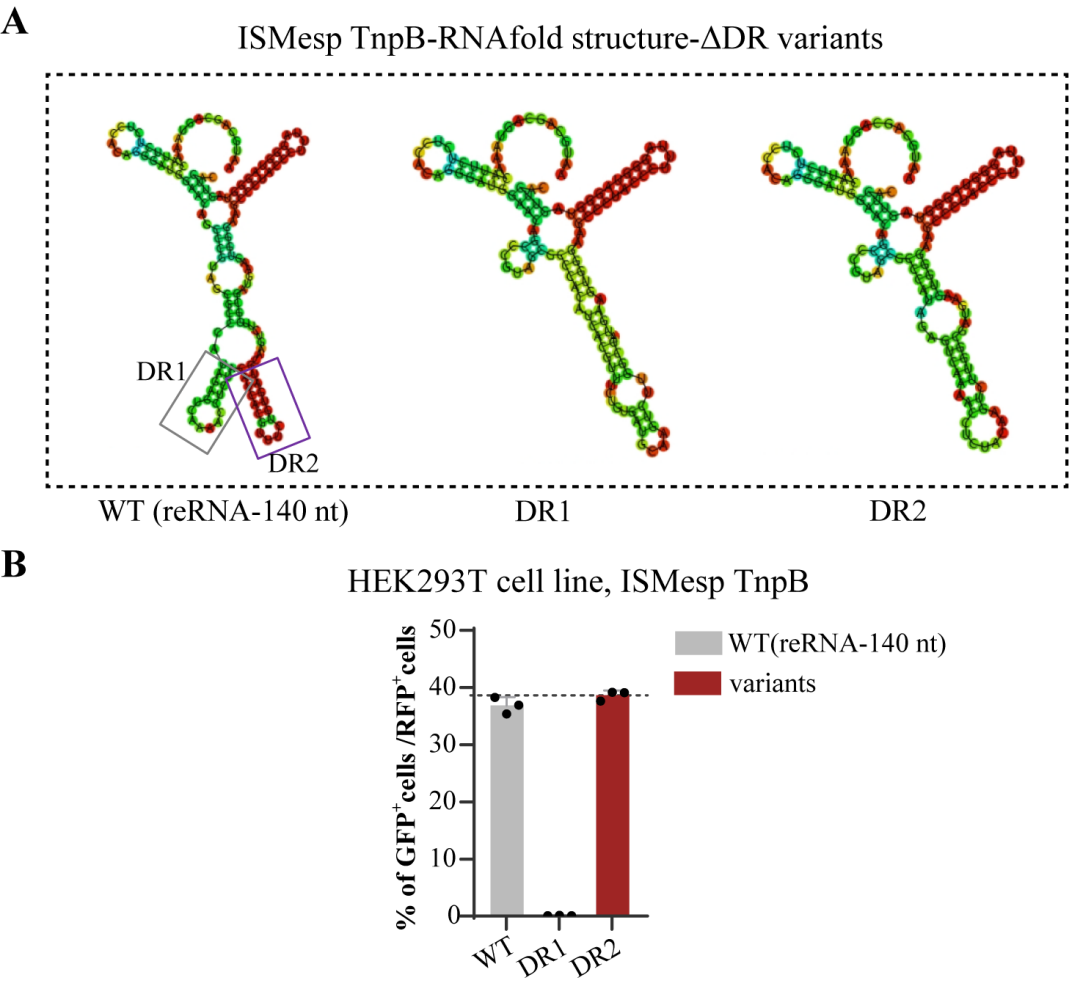

**Figure S6. Optimization of the reRNA DR truncation in the ISMesp TnpB system. A.** Secondary structures of wild-type (WT) and two DR truncation mutants predicted using RNAfold, with darker red indicating greater structural stability. **B.** GFP fluorescence activation efficiency of the two DR mutants. The gray bar represents the wild-type (WT), and the optimal variant identified above is DR2 variant. Values and error bars represent mean and s.d. (*n* = 3).

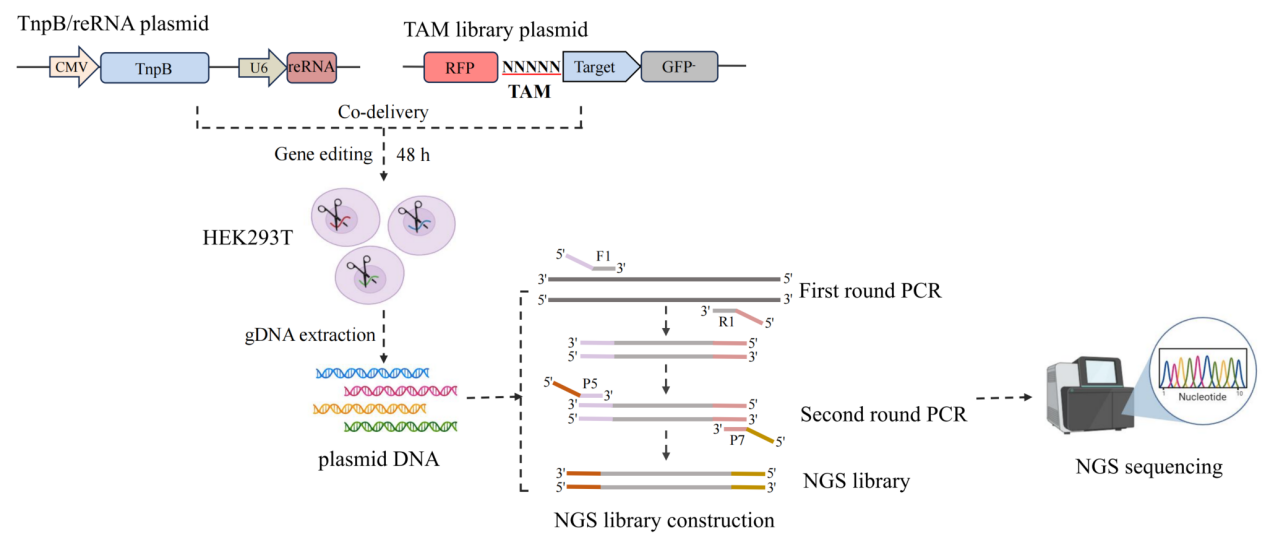

**Figure S7. Scheme of the TAM profiling workflow to determine TnpB preference.**

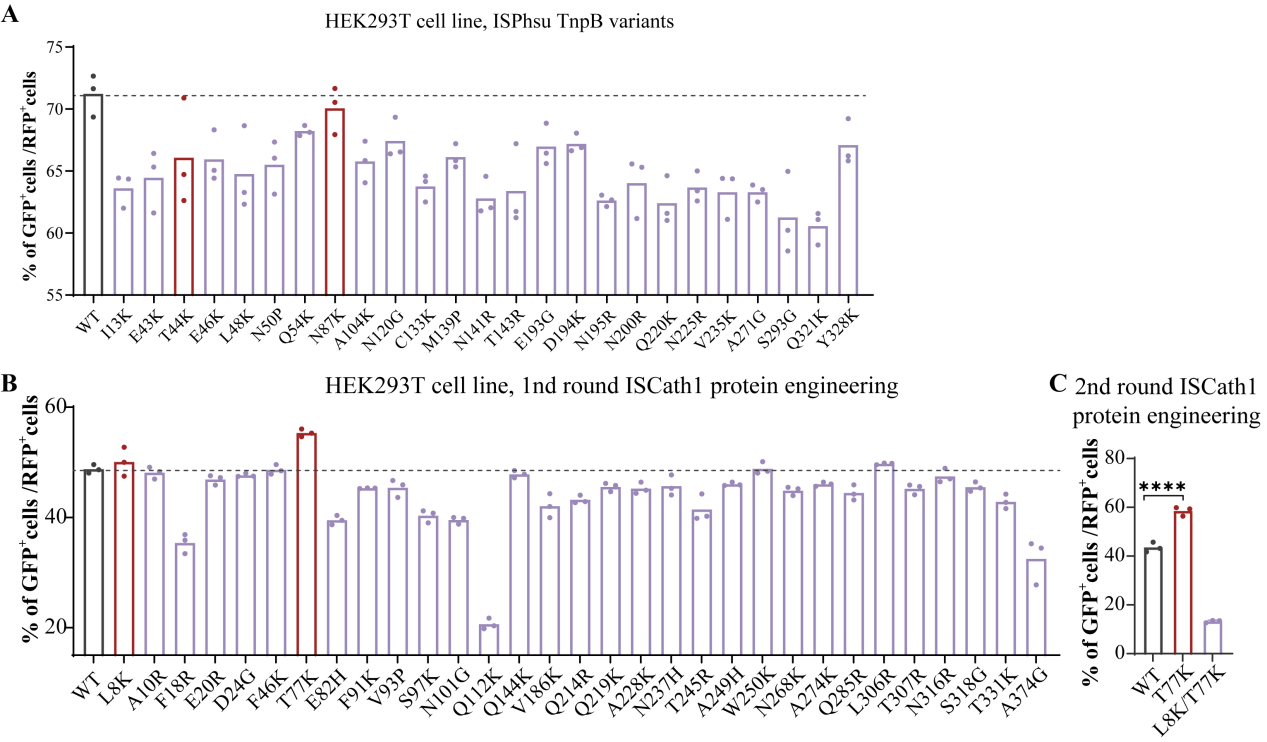

**Figure S8.** GFP activation efficiencies of various ISPhsu TnpB mutants. Gray indicates the unmutated wild‑type (WT), purple represents the different mutants, and red denotes the beneficial mutants. Values and error bars represent mean and s.d. (*n* = 3).

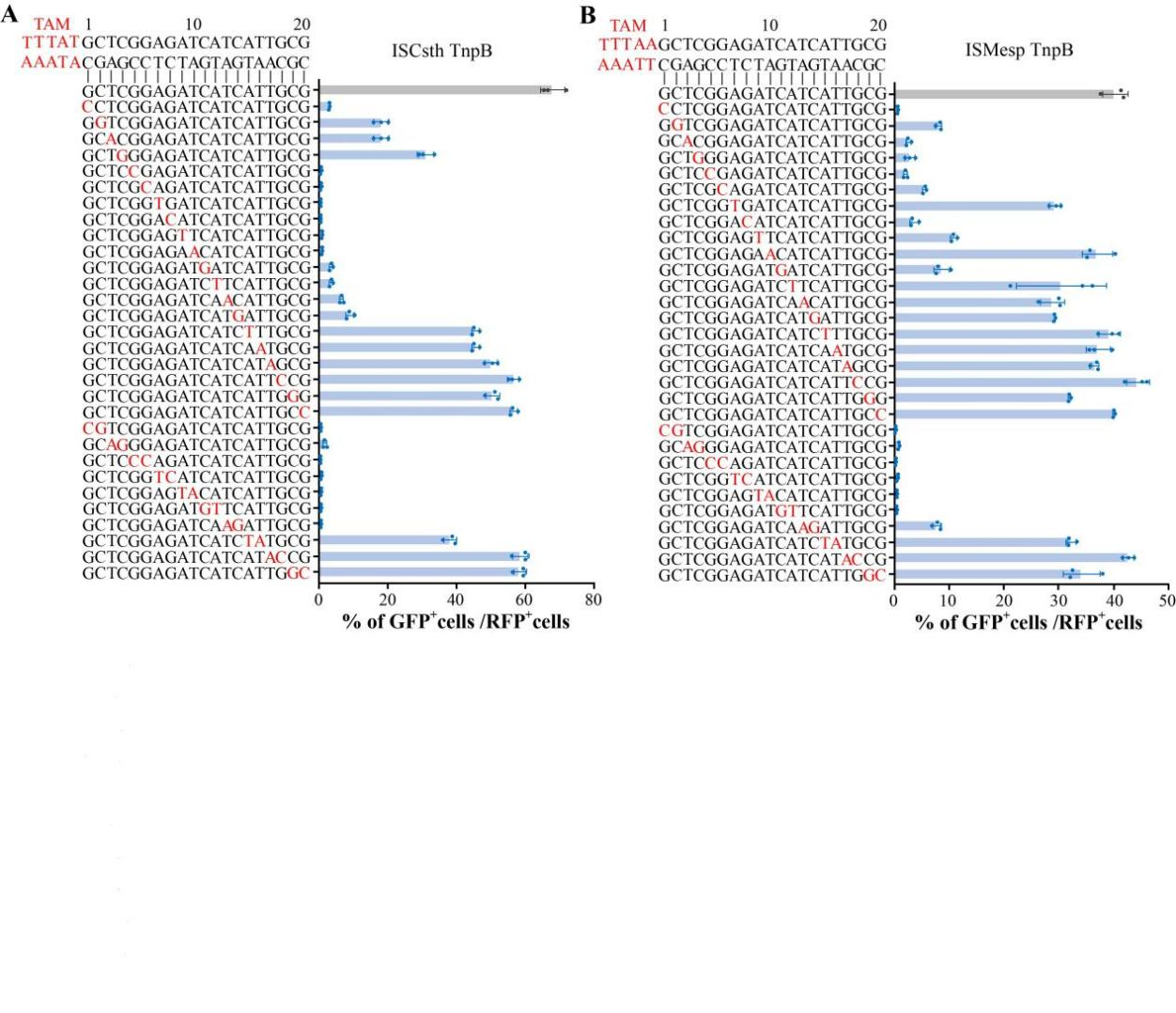

**Figure S9. Specificities of ISCsth (D40K/T197R) and ISMesp (V232K/D233R/N243R) TnpB-mediated genome editing in human cells. A.** Mismatch tolerance of ISCsth (TAM: TTTAT) to 1-nt or 2-nt mismatches in the reRNA guide **B.** Mismatch tolerance of ISMesp (TAM: TTTAA) to 1-nt or 2-nt mismatches in the reRNA guide. Values and error bars represent mean and s.d. (*n* = 3).

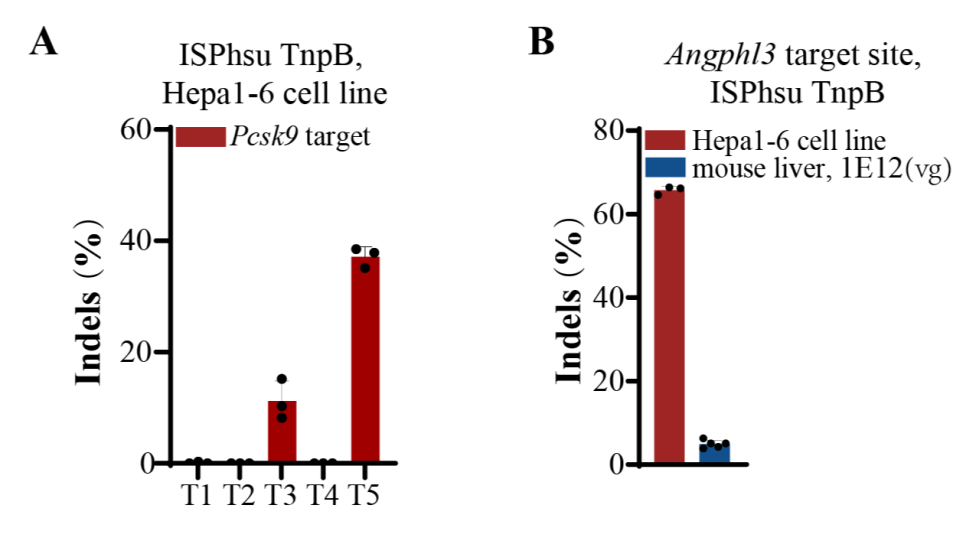

**Figure S10. ISPhsu TnpB-mediated gene editing in Hepa1-6 cell line and in vivo via single AAV delivery.** Detection of indel activity at five distinct mouse *Pcsk9* target sites in Hepa1-6 genomic DNA. Values and error bars represent mean and s.d. (*n* = 3).
